# Cellular thermometry constrains thermal contributions to sub-terahertz irradiation-enhanced axon elongation

**DOI:** 10.64898/2026.12.03.771043

**Authors:** Hiroki Fukumoto, Yuusuke Yamaguchi, Ryusei Tanaka, Hiroki Kato, Yoshinori Tatematsu, Madoka Suzuki, Yuichi Ogawa, Yoshiyuki Konishi

## Abstract

Recent studies have reported that terahertz (THz) irradiation affects various cellular functions. Because THz radiation is strongly absorbed by water in biological samples, potentially resulting in heating, the extent to which these effects arise from thermal or non-thermal mechanisms remains under debate. However, cellular temperature changes during THz irradiation have rarely been measured directly, limiting the quantitative evaluation of transient temperature increases, heat accumulation during repeated irradiation, and cell-to-cell variability in thermal responses. Here, we investigated axon elongation induced by pulsed sub-THz irradiation and characterized the associated thermal responses using a temperature-sensitive fluorescent probe. Cellular thermometry enabled the experimental determination of the transient temperature increase following irradiation and the cooling rate constant describing heat dissipation to the surrounding medium. These measurements, together with estimates of energy deposition in the culture system, allowed us to evaluate cellular temperature profiles under different irradiation conditions. Under the reference irradiation condition, the estimated cellular temperature increase was approximately 0.02 °C, despite the observed enhancement of axon elongation. Furthermore, systematic variation of the irradiation parameters revealed that the extent of axon elongation did not consistently correspond to the magnitude of cellular temperature changes. These findings indicate that the observed promotion of axon elongation cannot be readily explained by cellular heating alone. Our study establishes an experimentally constrained framework for evaluating cellular thermal responses to sub-THz irradiation and provides quantitative evidence to inform the distinction between thermal and non-thermal contributions to its biological effects.

## 1. Introduction

THz irradiation has been reported to affect various cellular processes [1–3], including gene expression and differentiation, cell proliferation, immune-related cellular responses, and neuronal function [4–7]. In the nervous system, THz irradiation has been reported to affect neurite outgrowth and neuronal morphology [8,9], as well as neuronal excitability, synaptic transmission, and synaptic plasticity [10,11]. Notably, effects on neurite outgrowth have also been reported following sub-THz and broadband THz irradiation [12–14]. Moreover, irradiation at 0.46 THz has been shown to enhance actin polymerization in vitro [15], suggesting that this frequency range may influence cytoskeletal processes relevant to neurite extension. These findings suggest that the sub-THz irradiation may modulate cellular functions including neurite outgrowth.

Despite these accumulating observations, the interpretation of THz-induced biological responses remains challenging because THz radiation is strongly absorbed by water, inevitably raising the possibility of thermal contributions [1–3]. In particular, temperature has been shown to influence neuronal morphological responses over different time scales, ranging from rapid neurite elongation to longer-term neurite outgrowth and differentiation [16,17]. Therefore, THz irradiation may influence cellular functions through local and transient temperature changes. Previous studies have assessed thermal contributions by measuring temperature changes in the culture medium or sample, or by estimating temperature increases based on THz absorption by water [6,15,18,19]. Nevertheless, the magnitude and temporal dynamics of temperature changes at the cellular level, particularly during pulsed and repeated irradiation, remain insufficiently characterized. In recent years, fluorescent temperature probes have been developed to monitor temperature changes at the cellular and subcellular levels [20,21]. These include fluorescent polymeric thermometers for intracellular temperature mapping [22] and small-molecule probes [23]. Among these, ERthermAC enables real-time monitoring of temperature changes through temperature-dependent changes in fluorescence intensity [24].

High-power pulsed gyrotrons provide a means to generate intense sub-THz radiation with controllable irradiation parameters [25]. In the present study, we used a gyrotron-based sub-THz irradiation system combined with a fluorescence microscope and intracellular fluorescence temperature probe ERthermAC to experimentally characterize cellular heating and cooling dynamics and to estimate thermal profiles under the irradiation conditions used for axon growth assays. Furthermore, by systematically varying the irradiation parameters and combining these experiments with cellular thermometry, we examined the relationship between temperature profiles and axon elongation.

## 2. Methods

### 2.1. Cell culture

Primary cultures of cerebellar granule neurons (CGNs) were prepared from the cerebella of postnatal day 5–6 mice, according to previously described protocols [26,27]. Before collecting the tissue, a litter of neonatal mice (Jcl:ICR, CLEA Japan, Tokyo, Japan, or Slc:ICR, Japan SLC, Inc., Hamamatsu, Japan) were housed with their mothers at 18–28 °C under a 10-h light/14-h dark cycle, with food and water available ad libitum. Following dissociation with trypsin and DNase solutions, the cerebella were suspended in Minimum Essential Medium (MEM, 11090-081, Thermo Fisher Scientific, Waltham, MA) supplemented with 10% iron-supplemented bovine calf serum (SH30072.03, Cytiva, Marlborough, MA), penicillin (100 units/ml, P7794, Sigma-Aldrich, St. Louis, MO), streptomycin sulfate (0.1 mg/ml, S9137, Sigma-Aldrich), glutamine (2 mM, G8540, Sigma-Aldrich), and KCl (25 mM, 163-03545, FUJIFILM Wako Pure Chemical Corporation, Osaka, Japan). For low-KCl media, KCl supplementation was omitted. A silicone chamber (flexiPERM slide; 94.6032.039, Sarstedt, Nümbrecht, Germany) was attached to a 35-mm olefin-bottom dish with a grid pattern (µ-Dish 35 mm, 81166, ibidi, Gräfelfing, Germany), pre-coated with poly-L-ornithine (P2533, Sigma-Aldrich), and 1.25 × 10^5^ or 8 × 10^5^ CGNs were seeded in the silicone chamber for axonal growth assay or cell thermometry, respectively. After one day of culture, the silicone chamber was removed to allow axonal extension [28], and the cells were transferred to MEM devoid of phenol red (51200–038, Thermo Fisher Scientific) supplemented with 20 mM HEPES pH 7.2 (340-01371, Dojindo Laboratories, Kamimashiki-gun, Japan) adjusted with KOH (168-21815, FUJIFILM Wako Pure Chemical Corporation), with the addition of cytosine β-D-arabinofuranoside (10 μM, 034–11954, FUJIFILM Wako Pure Chemical Corporation). Gene transfection was performed via electroporation as previously described [28]. For growth cone visualization, 3 μg of tdTomato-LifeAct (Addgene plasmid #54528) [29,30] and 1.25 μg of pmCherry-C1 (632524; Takara Bio Inc., Shiga, Japan) plasmids were mixed with 3 × 10^6^ CGNs in 70 μl of Dulbecco’s modified eagle medium (DMEM, 045-30285, FUJIFILM Wako Pure Chemical Corporation), placed in a cuvette with a 2-mm gap, and introduced using a CUY21-edit II pulse generator (BEX, Tokyo, Japan). Electroporation was conducted with a poring pulse of 275 V for 1 ms, followed by two sets of driving pulses with reversed polarity of 20 V for 50 ms, repeated five times at 50 ms intervals [28]

HEK293T cells (RCB2202) were obtained from the RIKEN BioResource Research Center (Tsukuba, Japan) and maintained in DMEM supplemented with 10% FetalClone III (SH30109.03, Cytiva), penicillin, streptomycin and glutamine. For cellular thermometry, cells were seeded at approximately 45% confluence in a silicone chamber attached to a poly-L-ornithine-coated 35-mm olefin-bottom dish with a grid. After three days of culture, the silicone chamber was removed, and the cells were used for thermometry.

### 2.2. Sub-THz irradiation and analysis of axonal growth

Sub-THz waves at 460 GHz were generated using a gyrotron source (Gyrotron FU CW GVIB, University of Fukui) [31] and delivered from below to CGNs cultured on olefin-bottom dishes through a waveguide with an inner diameter of 28 mm, as previously described [6,15]. Irradiation was performed using pulsed sub-THz waves under the conditions specified in the Results section. At a gyrotron output power of 10 W, the spatially averaged power density within the 1σ radius of the THz beam during irradiation pulses was approximately 2.8 W/cm². During irradiation, the culture dishes were maintained in a stage-top incubator (ZILCS or STXF-IX3WX, Tokai Hit, Shizuoka, Japan) under a humidified atmosphere containing 5% CO₂, with the culture medium temperature monitored using a temperature probe immersed in the medium and maintained at 36.7 °C by feedback-controlled heating. Half of the dish bottom was shielded with aluminum to provide a non-irradiated control within the same dish to minimize the effect of the variance between culture dishes.

For axonal growth analysis, axons on both the irradiated and non-irradiated sides of each dish were identified and imaged prior to irradiation. The same axons were subsequently identified using a grid on the bottom of the dish and imaged after irradiation. Cells were fixed with 4% paraformaldehyde (163–18435, FUJIFILM Wako Pure Chemical Corporation) in phosphate-buffered saline 2–3 h after the third irradiation for axon length analysis or immediately after the third irradiation for growth cone area analysis. Images were acquired using an Axiovert 200M microscope equipped with an MRm monochrome digital camera (Carl Zeiss, Oberkochen, Germany). Axon elongation and growth cone areas were measured using Fiji software [32]. The images were randomized for blinded analysis. The growth cone area was normalized to the corresponding pre-irradiation area.

### 2.3. Cell thermometry

For cellular temperature measurements, the cells were stained with the temperature-sensitive fluorescent dye ERthermAC (SCT057; Sigma-Aldrich) at 250 nM in DMEM for 30 min, followed by replacing the medium with 2 mL of fresh culture media. The stage-top chamber containing the cells was mounted onto an inverted microscope (IX71; Olympus, Tokyo, Japan). To enable simultaneous sub-THz irradiation and fluorescence imaging, a 20× long-working-distance objective lens (LUCPlanFL N; Olympus) was used, and sub-THz waves were directed onto the bottom of the culture dish using a lens (LAT500, Thorlabs, Newton, NJ) and a mirror positioned between the objective lens and the stage. Fluorescence images were acquired using an α6400 camera (Sony, Tokyo, Japan) at 25 fps. Fluorescence intensity was measured in cells near the center of the acquired images after background subtraction and normalized to the fluorescence intensity at a reference temperature of 36.7 °C (*F*_0_). A temperature calibration curve was obtained prior to the experiments under identical imaging conditions to convert the fluorescence intensity ratio (*F/F*₀) into cellular temperature changes (see Supplementary Methods). Temperature profiles during pulsed sub-THz irradiation were analyzed to determine the temperature increase during each pulse, the subsequent cooling dynamics, and the baseline temperature change between pulses (Fig. S1). The cooling rate constant (*k*_cool_) was determined by fitting the normalized temperature decay after irradiation to the following equation:

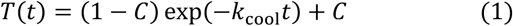

where *T*(*t*) represents the normalized temperature, t is the time after irradiation, and *C* is the offset parameter. The temperature increase during each irradiation pulse was corrected for cooling during the pulse using the experimentally determined *k*_cool_. The effective power density at the observation plane during cellular thermometry was estimated from the temperature increase in the culture medium and the spatial distribution of irradiation energy (Fig. S2; see Supplementary Methods).

### 2.4. Simulation of Cellular Temperature Profiles

Cellular temperature profiles during pulsed sub-THz irradiation in the axonal growth assay were simulated using the following differential equation:

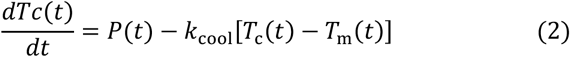

where *T*_c_ and *T*_m_ represent the cellular and medium temperatures, respectively; *P*(*t*) represents the irradiation-induced heating rate, which was set to the estimated heating rate during each pulse and to zero between pulses; and *k*_cool_ is the experimentally determined cooling rate constant. The heating rate during irradiation was determined from measurements in CGNs, as described above, and scaled according to the ratio of the power density used in the axonal growth experiments (2.8 W/cm²) to that used in cellular thermometry (5.3 W/cm²). The medium temperature was assumed to remain constant at 36.7 °C, consistent with the temperature controlled by the stage-top incubator in the axonal growth assay. This assumption was based on the small increase in bulk medium temperature expected under the irradiation conditions with low energy and the relatively long experimental duration, during which heat input was assumed to be balanced by heat dissipation to the surroundings. The differential equation was numerically integrated with a time step of 0.1 ms using the pulse duration and repetition frequency of each irradiation condition. Details of the parameter estimation are provided in the Supplementary Methods.

### 2.5. Data Analysis

Axon image quantification was performed in a blinded manner. Measurements from individual axons were pooled across independent experiments and compared between irradiated and non-irradiated groups using the two-sided Wilcoxon rank-sum test. Each independent experiment consisted of one culture dish containing both irradiated and non-irradiated regions. The numbers of independent experiments and analyzed axons are indicated in the figure legends, and the results of individual experiments are provided in Supplementary Table S1. No a priori sample size calculation or formal outlier testing was performed, and no data points were excluded from the analysis. Boxplots were generated using BoxPlotR [33]. Significance levels were indicated as *p < 0.05. Values are reported as median (interquartile range).

## 3. Results

### 3.1. Effect of sub-THz irradiation on axonal growth of cerebellar granule neurons

To examine the short-term effects of sub-THz irradiation on neuronal morphology, primary cultured cerebellar granule neurons (CGNs) were exposed to 460 GHz radiation generated by the gyrotron. To minimize the attenuation of sub-THz radiation by the culture dish, neurons were cultured on olefin-bottom dishes. During irradiation, the culture dishes were maintained in a stage-top incubator at 36.7 °C under a humidified atmosphere containing 5 % CO₂. The culture medium temperature was monitored using a temperature probe immersed in the media. Half of the dish bottom was shielded with aluminum foil to provide a non-irradiated control within the same dish (Fig. 1A). Neurons were subjected to sub-terahertz irradiation for 10 minutes each hour, repeated three times, and subsequently fixed 2 to 3 hours following the final irradiation. Irradiation was performed using pulses with an output power of 10 W, a pulse duration of 1 ms, and a repetition frequency of 10 Hz (Fig. 1B). The average power density within the 1σ radius of the THz beam was approximately 2.8 W/cm². No change in the displayed culture medium temperature was observed during irradiation sessions used for axonal growth assays. Axon elongation was quantified by comparing axon lengths before and after irradiation. In the non-irradiated region, most axons elongated, although some exhibited retraction. In the irradiated region, axonal elongation was significantly greater than in the non-irradiated region (14.7 [−4.3–25.1] µm in the no irradiation group versus 18.4 [5.9–38.9] µm in sub-THz irradiation, respectively; p = 0.047, Wilcoxon rank-sum test; Fig. 2A, B).

**Fig. 1.**
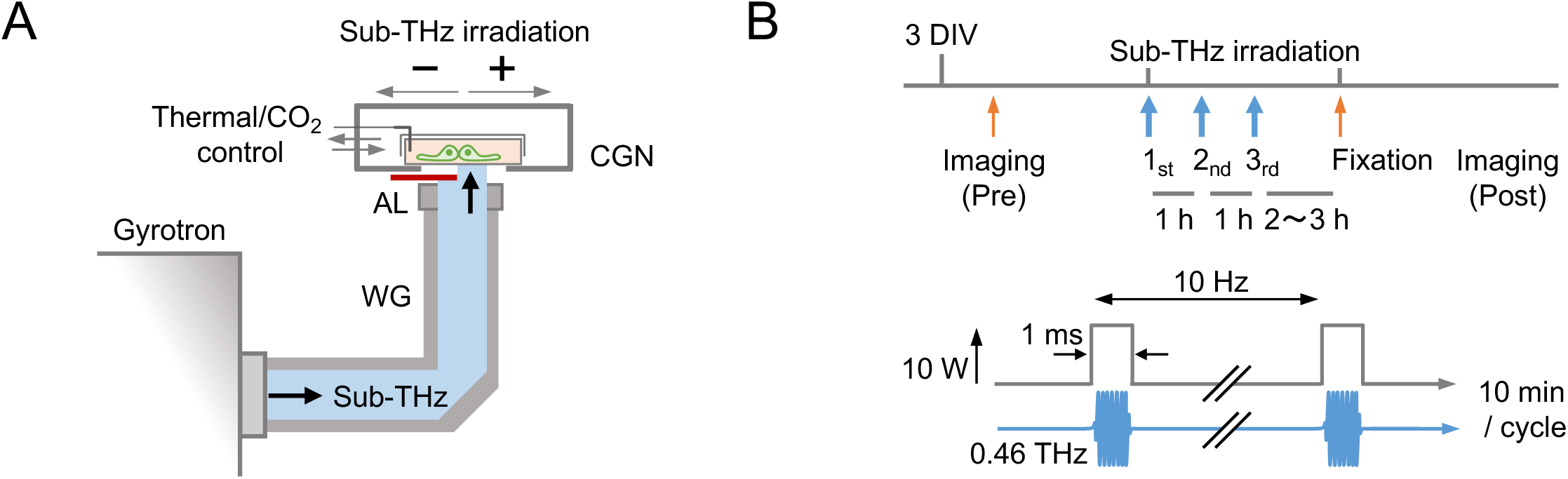
Schematic illustration of the experimental setup for sub-THz irradiation of cultured neurons. (A) Cerebellar granule neurons (CGNs) (3 DIV) cultured in olefin-bottom dishes with a grid pattern were placed in a stage-top incubator. Sub-THz (0.46 THz) pulses generated by a gyrotron (Gyrotron FU CW GVIB) were delivered from below the stage-top incubator through a waveguide (WG). Cells were maintained in a 5% CO₂ atmosphere, and the bulk culture medium temperature was monitored using an immersed temperature probe, and maintained at 36.7 °C using a feedback-controlled heating system. Half of each dish was shielded with aluminum foil (AL) to prevent sub-THz exposure and was used as an internal control. (B) Axonal images were acquired before irradiation to assess axon elongation. CGNs were exposed to sub-THz irradiation for 10 min every hour for three cycles and fixed within 2 to 3 h after the final irradiation period. The initial irradiation parameters were as follows: gyrotron output power, 10 W; pulse width, 1 ms; and pulse-repetition frequency, 10 Hz.

**Fig. 2.**
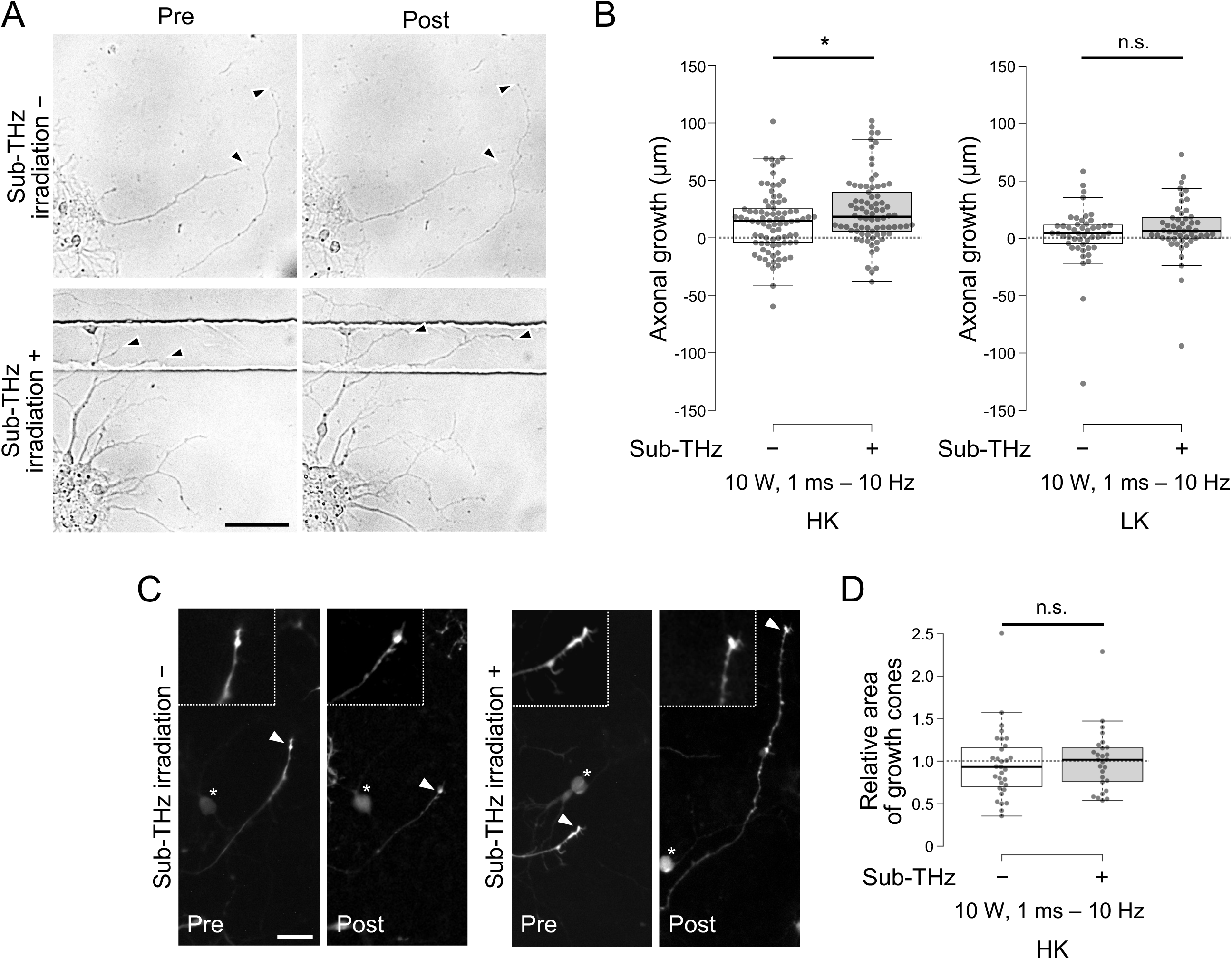
Sub-THz irradiation significantly enhanced the axonal growth of CGNs within several hours. (A) Representative bright-field images of CGNs (3 DIV) before and after irradiation. The same fields of view were identified using the grid pattern. Axons (arrowheads) from the unirradiated (−) and irradiated (+) regions of the same dish are shown. Scale bar, 50 μm. (B) Quantification of axonal elongation following irradiation with 0.46-THz pulses (10 W, 1 ms–10 Hz). Under high-KCl (HK) culture conditions, axonal elongation was significantly greater in the irradiated region (+) than in the unirradiated region (−) (n = 84 (−) and 78 (+) axons from four independent experiments). Under low-KCl (LK) conditions, axonal elongation was reduced, and no significant enhancement was observed with sub-THz irradiation (n = 48 (−) and 50 (+) axons from three independent experiments). (C, D) Analysis of axonal growth cones before (pre) and after (post) sub-THz irradiation. In this experiment, CGNs were fixed immediately after the third irradiation. No significant difference was observed in the relative change in growth cone area between the irradiated (+) and unirradiated sites (n = 31 (−) and 27 (+) axons from three independent experiments). Scale bar, 10 μm. Boxes indicate the 25th–75th percentiles, with horizontal lines representing medians. Whiskers denote the smallest and largest values within 1.5 times the interquartile range of the box. Individual data points are shown by dots. Statistical comparisons were performed using the Wilcoxon rank-sum test. \**p* < 0.05; n.s., not significant.

Next, we examined whether the effect of sub-THz irradiation depended on extracellular K⁺ concentration. Extracellular K⁺ concentration has been reported to influence neurite outgrowth and axonal branching in CGNs [34,35]. When the KCl concentration was reduced from 30 to 5 mM, axonal elongation was suppressed, and sub-THz irradiation did not significantly enhance axonal elongation under these conditions (4.4 [−4.4–11.4] µm in no irradiation versus 6.6 [0.3–17.8] µm in sub-THz irradiation respectively; p = 0.207, Wilcoxon rank-sum test; Fig. 2B). In contrast to axonal elongation, growth cone area was not significantly affected by sub-THz irradiation (0.9 [0.7–1.2] in no irradiation versus 1.0 [0.8–1.2] in sub-THz irradiation respectively; p = 0.526, Wilcoxon rank-sum test; Fig. 2C, D). These results demonstrate that pulsed sub-THz irradiation promotes short-term axonal elongation in CGNs under high-K⁺ culture conditions.

### 3.2. Analysis of cellular temperature during sub-THz irradiation

Despite maintaining a constant temperature in the culture medium during irradiation experiments, the precise extent of transient cellular temperature changes or heat accumulation due to continuous pulsed irradiation remains uncertain. Consequently, this study aimed to provide experimental evidence for these parameters by monitoring cellular temperature during sub-THz irradiation. Recent research has introduced fluorescent probes capable of detecting intracellular temperatures. Among these, small-molecule fluorescent dye-type probes exhibit rapid responses suitable for monitoring transient temperature changes [23,24]. This characteristic is crucial under the short-pulse sub-THz irradiation conditions employed in this study, rendering it suitable for evaluating the rapid thermal response immediately following irradiation. Additionally, ERthermAC, a fluorescent temperature probe that localizes to the endoplasmic reticulum, allows for the detection of temperature changes that closely mirror intracellular environments. To minimize disturbances to cellular temperature during imaging, fluorescence signals from neurons within a stage-top incubator were measured using an inverted fluorescence microscope. A long-working-distance objective lens was utilized to accommodate sub-THz irradiation, enabling sub-THz waves emitted from the gyrotron to be focused by the lens and directed onto the bottom surface of the dish via a mirror (Fig. 3A). This setup facilitated the measurement of fluorescence signals from cells stained with ERthermAC (Fig. 3B).

**Fig. 3.**
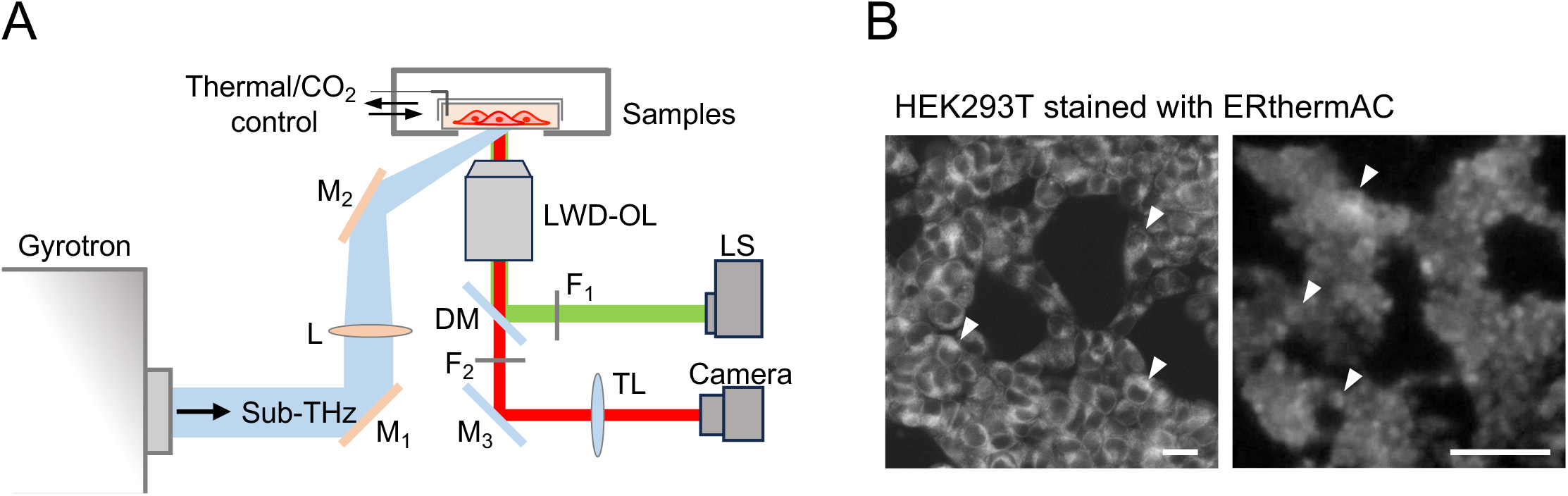
Experimental setup for cellular thermometry during sub-THz irradiation. (A) Schematic illustration of the experimental setup. Cells stained with the temperature-sensitive fluorescent dye ERthermAC were placed in a stage-top incubator and mounted on an inverted microscope. A long-working-distance objective lens (LWD-OL) was used for the fluorescence imaging. Sub-THz pulses generated by a gyrotron were focused using a lens (L) and directed to the sample through the space between the objective lens and the bottom of the dish using reflecting mirrors (M_1_ and M_2_). LS, light source; F, filter; DM, dichroic mirror; TL, tube lens; M_3_, fluorescence mirror. (B) Representative fluorescence images obtained using a conventional fluorescent microscope (left) and the system shown in A (right) of HEK293T cells stained with ERthermAC are shown. Arrowheads indicate representative cells. Scale bars, 20 μm.

Initially, the temperature dependence of ERthermAC in HEK293T cells was analyzed. Temperature calibration was conducted under identical imaging conditions on the day of the thermometry experiment. Consistent with previous findings, the ERthermAC signal exhibited a temperature-dependent decrease and demonstrated an approximately linear correlation with temperature within the range of 36.7–39.1 °C (Fig. 4A). In our imaging system, the relative fluorescence intensity of the ERthermAC signal (*F*/*F*_0_) normalized to the intensity at 36.7 °C (*F*_0_) decreased by 0.16 per 1 °C increase in temperature within this temperature range (Fig. 4A). Subsequently, ERthermAC signals were monitored concurrently with pulsed sub-THz irradiation. A pulse-dependent decrease in the fluorescence signal corresponding to the irradiation intervals was observed. Using calibration curves obtained from the same cell type, fluorescence changes were converted into estimated temperature changes, yielding waveforms corresponding to pulsed thermal responses (Fig. 4B). Increasing the pulse width from 100 to 200 ms resulted in higher peak temperature increases, indicating that the fluorescence signal changes followed the timescale of pulsed thermal responses. The gradual recovery of the signal between irradiation pulses suggested thermal relaxation toward the surrounding medium. Additionally, the progressive elevation of the baseline during repeated irradiation suggested a contribution from gradual heating of the surrounding medium (Fig. 4B). Based on the baseline changes, the sub-THz energy delivered to the culture dish during a 100-ms pulse was estimated to be 0.73 J, corresponding to an estimated power density of 5.3 W/cm² (Supplementary Methods). The cooling rate constant (*k*_cool_) was also calculated by fitting to the temperature decay, and it was determined to be 2.3 s⁻¹ in HEK293T cells (Fig. 4C).

**Fig. 4.**
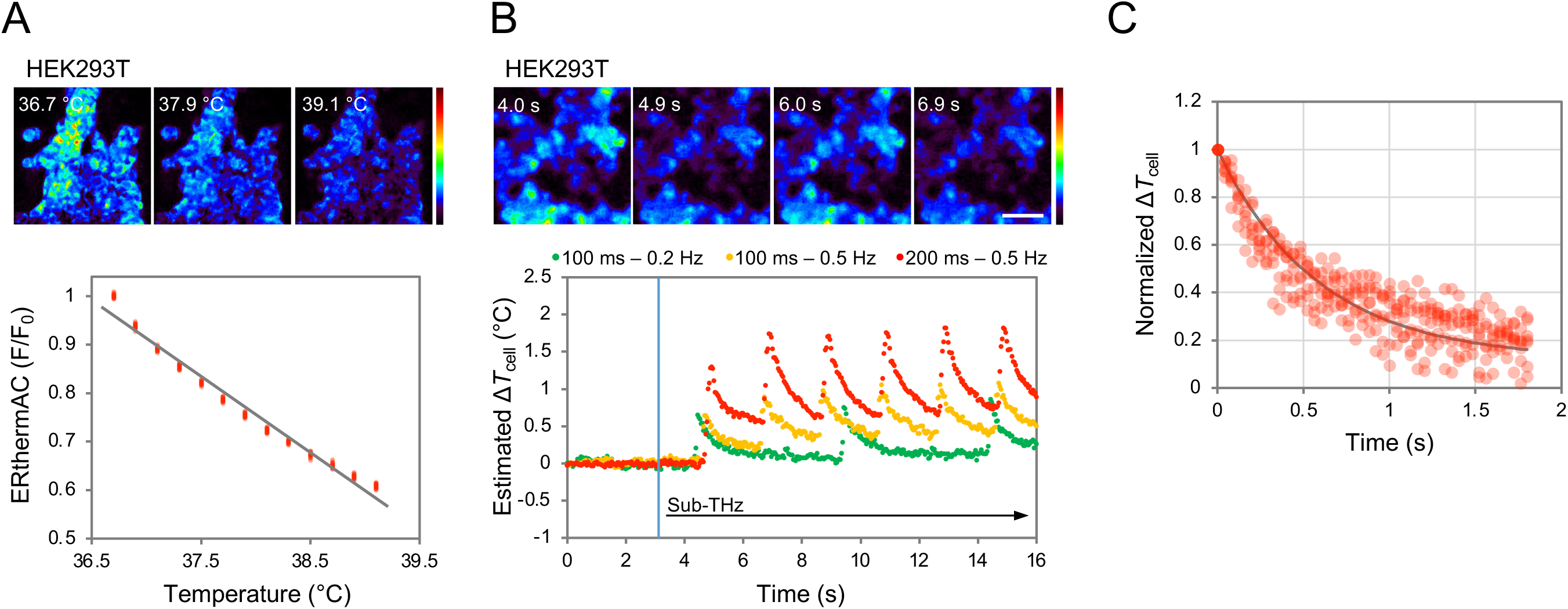
Analysis of cellular temperature using HEK293T cells. (A) Calibration of ERthermAC fluorescence against temperature. Representative fluorescence images of HEK293T cells stained with ERthermAC at the indicated temperatures are shown (top). The fluorescence intensity is displayed in a pseudo-color. The relationship between the culture medium temperature and normalized ERthermAC fluorescence intensity (*F*/*F*₀) is shown (bottom). Measurements were performed using the same imaging system as that used for cellular thermometry during sub-THz irradiation. The red traces indicate frame-to-frame fluctuations in fluorescence intensity, and the linear fit used for temperature calibration is shown. (B) Cellular temperature changes during sub-THz irradiation. Representative fluorescence images of HEK293T cells stained with ERthermAC during irradiation with 0.46-THz pulses (10 W, 200 ms, 0.5 Hz) are shown (top). The time courses of cellular temperature changes estimated from ERthermAC fluorescence using the calibration curve in (A) are shown for three irradiation conditions: 100 ms at 0.2 Hz, 100 ms at 0.5 Hz, and 200 ms at 0.5 Hz (bottom). The vertical line indicates the time when the terahertz wave irradiation shielding was removed. Peak temperature elevations increased with pulse width, whereas the baseline temperature elevation was associated with cumulative energy input. An initial increase in baseline temperature was observed following the onset of irradiation. Scale bars, 20 μm. (C) Analysis of cellular cooling dynamics following sub-THz irradiation. Temperature decay profiles following 100-ms sub-THz pulses were collected from eight separate irradiation trials, and the fitted exponential cooling curve is shown.

Subsequent evaluations of the ERthermAC signals were performed on the CGNs. In agreement with the findings from HEK293T cells, CGNs exhibited an approximately linear correlation between the relative fluorescence intensity of the ERthermAC signal (*F*/*F*_0_), normalized to the intensity at 36.7 °C (*F*_0_), and temperature, with a decrease of 0.11 per 1 °C increase in temperature within the calibrated temperature range of 36.5–38.1 °C (Fig. 5A). Because the estimated calibration slope was not identical to that of HEK293T cells, a CGN-specific calibration slope was used in the subsequent analysis. Similar to HEK293T cells, CGNs exhibited temperature responses that followed the irradiation pulse profile. During 100-ms pulse irradiation, the estimated peak temperature increase was higher in CGNs (0.95 °C) than in HEK293T cells (0.74 °C) (Fig. 5B). The cooling rate constant derived from the waveforms was 3.3 s⁻¹ for the CGNs (Fig. 5C). Considering cooling during pulse irradiation, the heating rates were estimated to be 11 K/s in CGNs and 8.3 K/s in HEK293T cells under these conditions (Supplementary Methods). These results demonstrate that fluorescence-based thermometry can detect transient cellular temperature changes induced by sub-THz irradiation. The experimentally determined thermal parameters for CGNs were subsequently used to estimate temperature changes under the weaker irradiation conditions employed in the axonal growth assays.

**Fig. 5.**
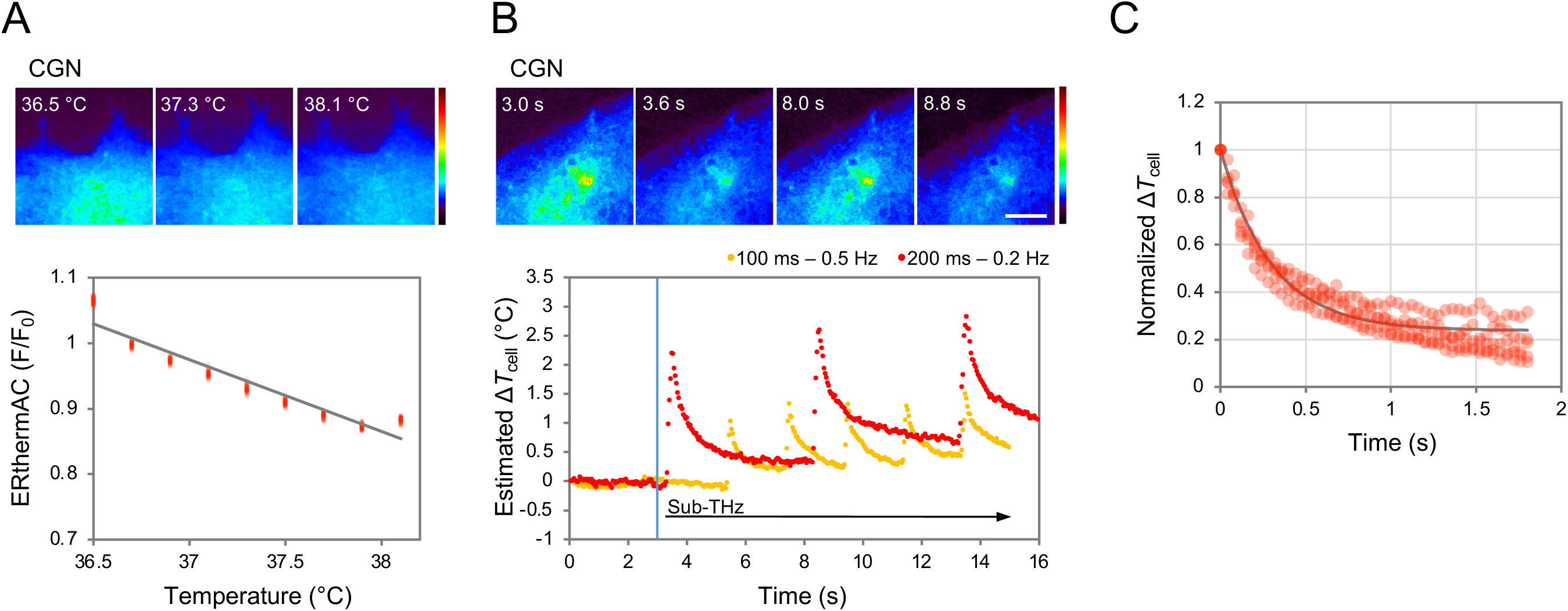
Analysis of cellular temperature dynamics in CGNs. (A) Calibration of ERthermAC fluorescence against temperature in CGNs. Representative fluorescence images of CGNs stained with ERthermAC at the indicated temperatures are shown (top). Fluorescence intensity is displayed in pseudocolor. The relationship between culture medium temperature and normalized ERthermAC fluorescence intensity (*F*/*F*_0_) is shown (bottom), as in Fig. 4A. (B) Cellular temperature changes during sub-THz irradiation. Representative fluorescence images of CGNs stained with ERthermAC during irradiation with 0.46-THz pulses (10 W, 200 ms, 0.2 Hz) are shown (top). Time courses of cellular temperature changes estimated from ERthermAC fluorescence using the calibration curve in (A) are shown for two irradiation conditions: 100 ms at 0.5 Hz and 200 ms at 0.2 Hz (bottom). Peak temperature increases under the 200–0.2 Hz irradiation condition were estimated by extrapolation beyond the calibrated temperature range. Scale bars, 20 μm. (C) Analysis of cellular cooling dynamics following sub-THz irradiation. Temperature decay profiles following 100-ms sub-THz pulses collected from six separate irradiation trials were fitted with a single-exponential cooling model, as in Fig. 4C. The fitted curve is shown.

### 3.3. Comparing the axonal growth effect and cellular temperature profile between different sub-THz pulse conditions

Upon monitoring the temperature profiles of CGNs during sub-THz irradiation, we investigated whether the effects on axonal growth correlated with the cellular thermal response induced by irradiation. To explore this, CGNs were subjected to irradiation under varying pulse conditions while maintaining the total sub-THz energy at the original parameter level. To distinguish the effects of irradiation parameters from those associated with total energy delivery, we compared pulse conditions with equivalent total irradiation energy. Axonal elongation was significantly enhanced by sub-THz irradiation even when the pulse width and frequency were altered from the original 1 ms–10 Hz to 0.5 ms–20 Hz (7.6 [−17.0–30.0] µm in no irradiation versus 19.4 [4.4–42.3] µm in sub-THz irradiation; p = 0.024, Wilcoxon rank-sum test; Fig. 6A) and 10 ms–1 Hz (13.7 [−13.7–39.5] µm in no irradiation versus 23.4 [4.3–48.8] µm in sub-THz irradiation; p = 0.031, Wilcoxon rank-sum test; Fig. 6B). In contrast, no enhancement of axonal elongation was apparent under the 1 W, 10 ms–10 Hz condition, in which the output power was reduced tenfold and the pulse width was increased accordingly (12.8 [−6.7–32.8] µm in no irradiation versus 8.8 [−9.9–31.3] µm in sub-THz irradiation; p = 0.378, Wilcoxon rank-sum test; Fig. 6C). These observations challenge the notion that a mere increase in cell temperature is responsible for axonal outgrowth. Nonetheless, it remains possible that variations in the degree of transient temperature rise could account for the differences in outgrowth-promoting effects.

**Fig. 6.**
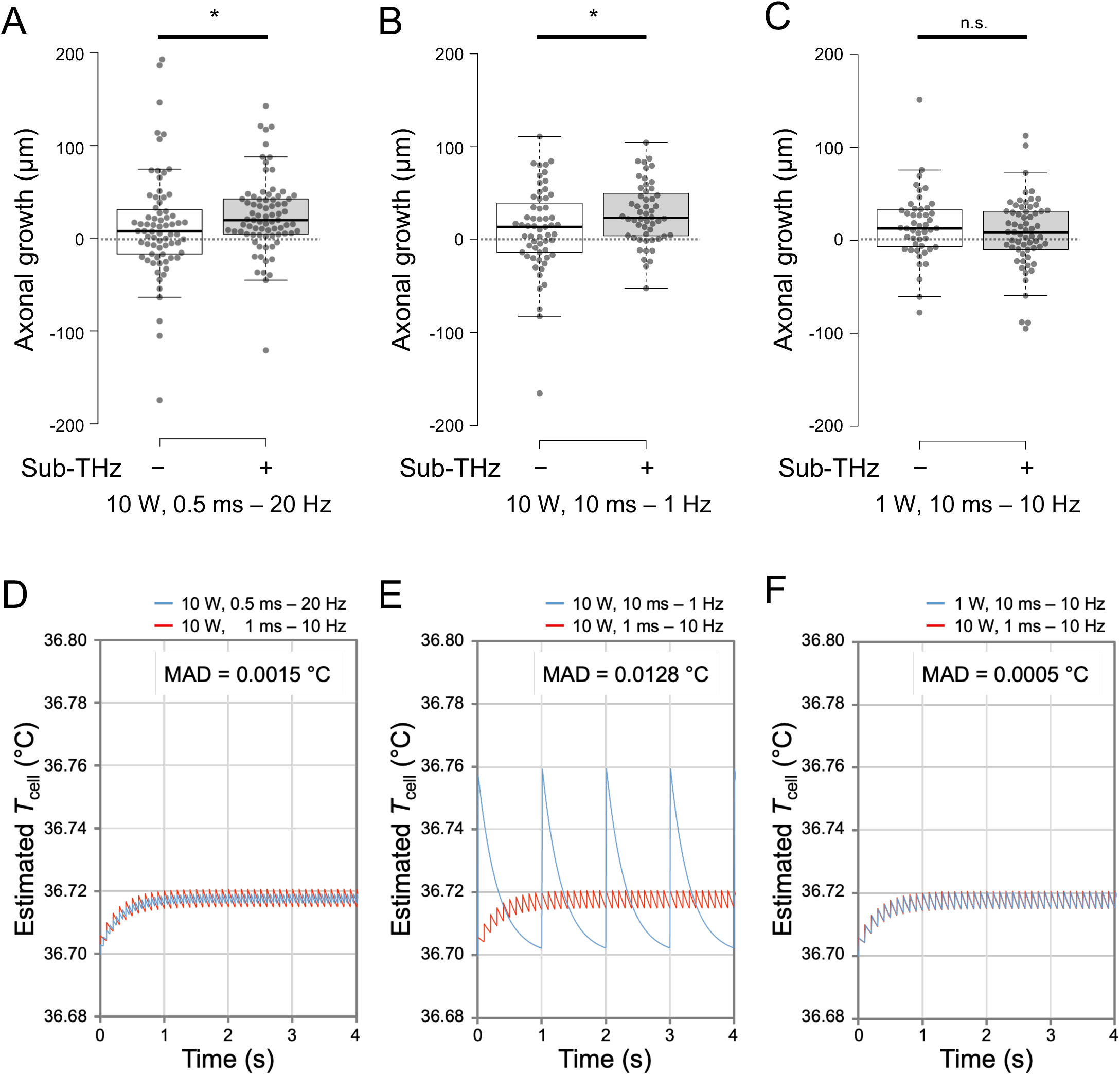
Comparison of axon elongation and estimated cellular temperature profiles under different sub-THz irradiation conditions. (A–C) Axon elongation of CGNs following sub-THz irradiation under different pulse conditions. The experiments were performed in high-KCl medium as described in Fig. 2. The irradiation parameters were varied while maintaining the same total irradiation energy as the original condition (10 W, 1 ms–10 Hz): (A) 10 W, 0.5 ms–20 Hz; (B) 10 W, 10 ms–1 Hz; and (C) 1 W, 10 ms–10 Hz. Axon elongation was compared between the irradiated (+) and non-irradiated (−) regions of the same dish ((A): n = 72 (−) and 77 (+) axons, (B): n = 59 (−) and 52 (+) axons, (C): n = 47 (−) and 63 (+) axons from three independent experiments). Whiskers denote the smallest and largest values within 1.5 times the interquartile range of the box. Individual data points are shown as dots. Statistical comparisons were performed using the Wilcoxon rank-sum test. \**p* < 0.05; n.s., not significant. (D–F) Estimated cellular temperature profiles corresponding to the irradiation conditions in (A–C), respectively (blue lines), compared with the original condition (10 W, 1 ms, 10 Hz; red lines). Temperature profiles were calculated using experimentally determined heating and cooling parameters. Mean absolute difference (MAD) in temperature was calculated over the first 10 s of irradiation.

We conducted an analysis of time-dependent temperature variations under each irradiation condition. To examine the effects on axonal outgrowth, the energy delivered was less than that used in the temperature response analysis, making direct measurement challenging owing to the limitations of the irradiation system. Consequently, we calculated the temperature change of CGNs during irradiation using experimentally obtained parameters (Fig. 5 and Supplementary Methods). As no temperature change in the culture medium was detected during irradiation, it was assumed that the heating and cooling of the medium were in equilibrium throughout the experiment, maintaining a constant medium temperature during irradiation. The heating rate of CGNs during the irradiation pulse at a 10 W output was estimated to be 0.0058 °C per millisecond. Under the 1 ms–10 Hz condition, although repeated irradiation led to a slight increase in cell temperature, it stabilized after approximately one second, with the temperature difference from the medium remaining approximately 0.02 °C (Fig. 6D). Both the transient temperature rise from pulsed irradiation and the mean cellular temperature elevation were suggested to be minimal compared to the temperature increases previously reported to enhance neurite outgrowth.

Subsequently, we analyzed the effects of varying irradiation parameters on temperature changes. To quantify differences in the temperature profiles, we calculated the mean absolute difference (MAD) in temperature between each irradiation condition and the reference condition (10 W, 1 ms–10 Hz) over the first 10 s of irradiation (Supplementary Methods). Under the 0.5 ms–20 Hz condition, which exhibited a comparable axonal outgrowth-promoting effect, the instantaneous temperature change per irradiation pulse was reduced owing to the halved pulse duration. However, since the net irradiation energy remained constant, the long-term temperature profile was nearly identical (MAD = 0.0015 °C, Fig. 6D). In contrast, under the 10 ms–1 Hz condition, the pulse duration increased tenfold, resulting in a greater temperature increase per irradiation pulse. The cooling period also increased tenfold, leading to a larger transient temperature fluctuation due to irradiation (MAD = 0.0128 °C, Fig. 6E). Conversely, under the 1 W, 10 ms–10 Hz condition, where no axonal outgrowth-promoting effect was observed, the power density during irradiation decreased to one-tenth. Nevertheless, the energy per pulse remained unchanged due to the increased pulse width, and aside from a slightly delayed peak in transient temperature rise, the temperature change profile was almost identical to the original condition (MAD = 0.0005 °C, Fig. 6F). These findings suggest that variations in the transient temperature change did not correspond to the observed axonal outgrowth responses; thus, the observed axonal growth responses could not be readily explained by the estimated cellular temperature profiles alone.

## 4. Discussion

### 4.1. Sub-THz irradiation modulates axonal growth

THz radiation has been reported to affect various cellular processes, including neuronal functions. However, because THz radiation is strongly absorbed by water, distinguishing specific cellular responses to THz irradiation from those arising from heating remains a fundamental issue in interpreting THz bioeffects. Promotion of neurite growth within the sub-THz to several-THz range has been documented in various nervous systems [8–10,12,14]. The axon elongation observed at 0.46 THz in this study is consistent with these previous findings, further supporting the notion that THz irradiation can enhance neuronal growth in CGNs. While earlier studies involved repeated irradiation over several days, the current study demonstrated axon elongation within approximately 5 hours of initiating sub-THz wave irradiation. This relatively rapid response suggests that a mechanism involving significant transcriptional reprogramming is unlikely. Such a rapid response may offer an experimental opportunity to explore the primary cellular processes linking sub-THz irradiation to neuronal responses. In contrast, sub-THz irradiation did not significantly promote axon elongation under low-KCl conditions, in which axonal growth was suppressed, and did not significantly alter growth cone area. These observations suggest that sub-THz irradiation may accelerate ongoing axonal growth processes under growth-permissive conditions, rather than initiating a distinct growth program.

The growth cone is a structure that plays an important role in axon elongation; however, in our experiments, no effect of sub-THz irradiation was observed on its area. Because axonal extension depends on dynamic cytoskeletal remodeling rather than growth cone size alone, the absence of a change in growth cone area does not exclude modulation of actin or microtubule dynamics which have been reported to be affected by THz irradiation [6,15,36]. In addition, sub-THz irradiation has been reported to affect protein hydration dynamics [37] and membrane organization [38] , although underlying mechanisms for enhancing axonal elongation remain unclear.

### 4.2. Cellular thermometry captures temperature dynamics during sub-THz irradiation

As noted by Sulatsky et al., the possibility that thermal effects induced by THz irradiation contribute to the observed biological responses cannot be excluded [8]. In particular, neurite outgrowth is highly temperature-sensitive, and local heating by several degrees using an infrared laser has been reported to induce more than 10 μm neurite extension within 1 min [16]. Therefore, evaluation of THz-induced heating requires consideration of not only the bulk temperature and the absorption of THz radiation by water but also transient temperature changes within cells and heat accumulation during repeated irradiation.

In this study, cellular temperature changes were monitored using the fluorescence signal of a small-molecule thermometer, ERthermAC. The fluorescence of ERthermAC decreased with increasing temperature due to enhanced intramolecular rotation. We selected ERthermAC because its temperature-sensitive fluorescence is based primarily on intramolecular rotation, in contrast to fluorescent polymeric thermometers, whose temperature responses involve changes in hydration and polymer conformation. Nevertheless, potential contributions from non-thermal effects on the probe cannot be completely excluded, as fluorescent intracellular thermometry may be influenced by factors other than temperature [20]. Importantly, the temperature dependence of ERthermAC fluorescence was calibrated using conventional heating, and the post-irradiation relaxation of its fluorescence signal was well described by an exponential cooling model, supporting the interpretation that the observed fluorescence changes primarily reflected temperature dynamics. Taking advantage of the high instantaneous output of the gyrotron, we obtained time-resolved temperature profiles during repeated pulse irradiation and extracted parameters describing temperature rise, accumulation, and relaxation. These parameters differed among cell types, indicating that cellular temperature profiles can be determined under conditions closely matching those used for biological experiments.

### 4.3. Estimated cellular temperature dynamics do not fully account for axon elongation enhancement

Although temperature changes cannot be directly measured in thin axons, their high surface-to-volume ratio is expected to facilitate rapid thermal equilibration with the surrounding medium. Based on the experimentally determined heating and cooling parameters, the cellular temperature increase under the reference irradiation condition (10 W, 1 ms, 10 Hz) was estimated to be approximately 0.02 °C, which is substantially smaller than the temperature elevations previously reported to promote neurite elongation (e.g., 2–3 °C). Furthermore, comparisons across irradiation conditions revealed no consistent relationship between cellular temperature dynamics and axonal elongation. When the pulse width was increased from 1 to 10 ms while the output power was reduced from 10 to 1 W, the heating rate during each pulse decreased, whereas the overall temperature profile remained similar to that under the 10-W, 1-ms condition. However, the lower-power condition did not significantly promote axon elongation. Thus, the growth-promoting effect was not consistently associated with either the estimated temperature elevation or the overall cellular temperature.

These observations suggest that the instantaneous irradiation intensity, rather than cellular heat accumulation alone, may contribute to the growth-promoting effect observed under our experimental conditions. However, previous studies have reported neurite growth modulation at substantially lower irradiation intensities [12–14], in some cases over longer experimental periods. Differences in irradiation protocols, including continuous versus pulsed exposure, exposure duration, and irradiation frequency, as well as neuronal preparations and developmental stages, may account for these apparent differences. Nevertheless, energy deposition in cells and the resulting cellular temperature profiles under such diverse irradiation conditions remain poorly characterized. The apparent dependence of axonal responses on pulse parameters despite equivalent total irradiation energy raises the possibility that nonlinear responses at the molecular or cellular level contribute to the biological effects of THz irradiation. Quantitative characterization of cellular temperature dynamics, as demonstrated in this study, may provide a basis for investigating such responses and comparing biological effects across diverse irradiation protocols.

### 4.4. Conclusion

In this study, we established an experimental framework for evaluating cellular temperature dynamics during sub-THz irradiation. By comparing the axonal elongation and estimated cellular temperature profiles under different irradiation conditions, we showed that the growth-promoting effects of sub-THz irradiation could not be readily explained by cellular heating alone. Our findings highlight the importance of considering the temporal structure of irradiation in understanding the biological effects of THz radiation and provide a quantitative basis for evaluating thermal contributions to these effects.

## Ethical declaration

Animal handling procedures adhered to institutional regulations for animal research and were approved by the Animal Ethics Committee of the University of Fukui (approval numbers: R02901, R03093, R04083, R05082, R06070, and R07060).

## CRediT authorship contribution statement

**Hiroki Fukumoto**: Investigation, Formal analysis. **Yuusuke Yamaguchi**: Investigation, Formal analysis, Methodology, Resources. **Ryusei Tanaka**: Investigation, Formal analysis. **Hiroki Kato**: Investigation, Formal analysis. **Yoshinori Tatematsu**: Resources. **Madoka Suzuki**: Methodology, Conceptualization. **Yuichi Ogawa**: Methodology, Conceptualization, Supervision. **Yoshiyuki Konishi**: Writing – original draft, Investigation, Formal analysis, Methodology, Software, Conceptualization, Supervision.

## Data availability

Data will be made available upon request.

## Acknowledgements

tdTomato-LifeAct-7 was a gift from Michael Davidson (Addgene plasmid # 54528). We thank Dr. Hiromichi Hoshina and Dr. Shota Yamazaki for helpful discussions and valuable suggestions.

## Declaration of generative AI and AI-assisted technologies in the manuscript preparation process

During the preparation of this work, the authors used Paperpal and ChatGPT to improve readability. After using these tools, the authors reviewed and edited the content as needed and take full responsibility for the content of the publication.

## Abbreviations

CGN,: cerebellar granule neuron
DIV,: days *in vitro*
DMEM, Dulbecco’s modified Eagle medium
HK, high-KCl
LK, low-KCl
MEM, minimum essential medium
THz, terahertz

## References

[1] G.J. Wilmink, J.E. Grundt, Invited review article: Current state of research on biological effects of terahertz radiation, in: J. Infrared Millim. Terahertz Waves, 2011: pp. 1074–1122. 10.1007/s10762-011-9794-5.

[2] O.P. Cherkasova, D.S. Serdyukov, E.F. Nemova, A.S. Ratushnyak, A.S. Kucheryavenko, I.N. Dolganova, G. Xu, M. Skorobogatiy, I. V. Reshetov, P.S. Timashev, I.E. Spektor, K.I. Zaytsev, V. V. Tuchin, Cellular effects of terahertz waves, J. Biomed. Opt. 26 (2021) 1–53. 10.1117/1.jbo.26.9.090902.

[3] J. Zhang, S. Li, W. Le, Advances of terahertz technology in neuroscience: Current status and a future perspective, iScience 24 (2021) 103548. 10.1016/j.isci.2021.103548.

[4] J. Bock, Y. Fukuyo, S. Kang, M. Lisa Phipps, L.B. Alexandrov, K.O. Rasmussen, A.R. Bishop, E.D. Rosen, J.S. Martinez, H.T. Chen, G. Rodriguez, B.S. Alexandrov, A. Usheva, Mammalian stem cells reprogramming in response to terahertz radiation, PLoS One 5 (2010). 10.1371/journal.pone.0015806.

[5] M. Liu, J. Liu, W. Liang, B. Lu, P. Fan, Y. Song, M. Wang, Y. Wu, X. Cai, Recent advances and research progress on microsystems and bioeffects of terahertz neuromodulation, Microsyst. Nanoeng. 9 (2023). 10.1038/s41378-023-00612-1.

[6] S. Yamazaki, Y. Ueno, R. Hosoki, T. Saito, T. Idehara, Y. Yamaguchi, C. Otani, Y. Ogawa, M. Harata, H. Hoshina, THz irradiation inhibits cell division by affecting actin dynamics, PLoS One 16 (2021). 10.1371/journal.pone.0248381.

[7] Q. Zhang, W. Wang, S. Shang, X. Li, T. Zhao, P. Zhang, D. Wu, K. Zhou, X. Lu, Unveiling the immune-modulating power of THz-FEL irradiation, J. Photochem. Photobiol. B 259 (2024). 10.1016/j.jphotobiol.2024.113017.

[8] M.I. Sulatsky, M. V. Duka, O.A. Smolyanskaya, Stimulation of neurite growth under broadband pulsed THz radiation, Physics of Wave Phenomena 22 (2014) 197–201. 10.3103/S1541308X14030066.

[9] S. Ma, P. Ding, Z. Zhou, H. Jin, X. Li, Y. Li, Terahertz Radiation Modulates Neuronal Morphology and Dynamics Properties, Brain Sci. 14 (2024). 10.3390/brainsci14030279.

[10] X. Zhao, M. Zhang, Y. Liu, H. Liu, K. Ren, Q. Xue, H. Zhang, N. Zhi, W. Wang, S. Wu, Terahertz exposure enhances neuronal synaptic transmission and oligodendrocyte differentiation in vitro, iScience 24 (2021). 10.1016/j.isci.2021.103485.

[11] L. Sun, M. Chen, H. Wang, J. Dong, L. Zhao, R. Peng, CaMKIIδ Promotes Synaptic Plasticity under Terahertz Wave Radiation by Activation of the NF-κB Pathway, J. Phys. Chem. Lett. 13 (2022) 5925–5931. 10.1021/acs.jpclett.2c00775.

[12] S. Ma, Z. Li, S. Gong, C. Lu, X. Li, Y. Li, High Frequency Electromagnetic Radiation Stimulates Neuronal Growth and Hippocampal Synaptic Transmission, Brain Sci. 13 (2023). 10.3390/brainsci13040686.

[13] S. Ma, Z. Li, S. Gong, C. Lu, X. Li, Y. Li, The laws and effects of terahertz wave interactions with neurons, Front. Bioeng. Biotechnol. 11 (2023). 10.3389/fbioe.2023.1147684.

[14] M. V. Tsurkan, O.A. Smolyanskaya, V.G. Bespalov, V.A. Penniyainen, A. V. Kipenko, E. V. Lopatina, B. V. Krylov, Changing growth of neurites of sensory ganglion by terahertz radiation, in: Terahertz Technology and Applications V, SPIE, 2012: p. 82610S. 10.1117/12.909350.

[15] S. Yamazaki, M. Harata, T. Idehara, K. Konagaya, G. Yokoyama, H. Hoshina, Y. Ogawa, Actin polymerization is activated by terahertz irradiation, Sci. Rep. 8 (2018). 10.1038/s41598-018-28245-9.

[16] K. Oyama, V. Zeeb, Y. Kawamura, T. Arai, M. Gotoh, H. Itoh, T. Itabashi, M. Suzuki, S. Ishiwata, Triggering of high-speed neurite outgrowth using an optical microheater, Sci. Rep. 5 (2015). 10.1038/srep16611.

[17] S. Chuma, K. Kiyosue, T. Akiyama, M. Kinoshita, Y. Shimazaki, S. Uchiyama, S. Sotoma, K. Okabe, Y. Harada, Implication of thermal signaling in neuronal differentiation revealed by manipulation and measurement of intracellular temperature, Nature Communications 15 (2024). 10.1038/s41467-024-47542-8.

[18] S.Z. Tan, P.C. Tan, L.Q. Luo, Y.L. Chi, Z.L. Yang, X.L. Zhao, L. Zhao, J. Dong, J. Zhang, B.W. Yao, X.P. Xu, G. Tian, J.K. Chen, H. Wang, R.Y. Peng, Exposure Effects of Terahertz Waves on Primary Neurons and Neuron-like Cells Under Nonthermal Conditions, Biomedical and Environmental Sciences 32 (2019) 739–754. 10.3967/bes2019.094.

[19] E. Hu, Q. Zhang, S. Shang, Y. Jiang, X. Lu, Continuous wave irradiation at 0.1 terahertz facilitates transmembrane transport of small molecules, iScience 25 (2022). 10.1016/j.isci.2022.103966.

[20] M. Suzuki, T. Plakhotnik, The challenge of intracellular temperature, Biophys. Rev. 12 (2020) 593–600. 10.1007/s12551-020-00683-8.

[21] J. Zhou, B. del Rosal, D. Jaque, S. Uchiyama, D. Jin, Advances and challenges for fluorescence nanothermometry, Nat. Methods 17 (2020) 967–980. 10.1038/s41592-020-0957-y.

[22] K. Okabe, N. Inada, C. Gota, Y. Harada, T. Funatsu, S. Uchiyama, Intracellular temperature mapping with a fluorescent polymeric thermometer and fluorescence lifetime imaging microscopy, Nat. Commun. 3 (2012) 705. 10.1038/ncomms1714.

[23] S. Arai, S.C. Lee, D. Zhai, M. Suzuki, Y.T. Chang, A molecular fluorescent probe for targeted visualization of temperature at the endoplasmic reticulum, Sci. Rep. 4 (2014). 10.1038/srep06701.

[24] R. Kriszt, S. Arai, H. Itoh, M.H. Lee, A.G. Goralczyk, X.M. Ang, A.M. Cypess, A.P. White, F. Shamsi, R. Xue, J.Y. Lee, S.C. Lee, Y. Hou, T. Kitaguchi, T. Sudhaharan, S. Ishiwata, E.B. Lane, Y.T. Chang, Y.H. Tseng, M. Suzuki, M. Raghunath, Optical visualisation of thermogenesis in stimulated single-cell brown adipocytes, Sci. Rep. 7 (2017). 10.1038/s41598-017-00291-9.

[25] Y. Yamaguchi, T. Saito, Y. Tatematsu, S. Ikeuchi, V.N. Manuilov, J. Kasa, M. Kotera, T. Idehara, S. Kubo, T. Shimozuma, K. Tanaka, M. Nishiura, High-power pulsed gyrotron for 300 GHz-band collective Thomson scattering diagnostics in the Large Helical Device, Nuclear Fusion 55 (2015) 013002. 10.1088/0029-5515/55/1/013002.

[26] T. Seno, T. Ikeno, K. Mennya, M. Kurishita, N. Sakae, M. Sato, H. Takada, Y. Konishi, Kinesin-1 sorting in axons controls the differential retraction of arbor terminals, J. Cell Sci. 129 (2016) 3499–3510. 10.1242/jcs.183806.

[27] M. Hirai, K. Suzuki, Y. Kassai, Y. Konishi, 3-Nitrotyrosine shortens axons of non-dopaminergic neurons by inhibiting mitochondrial motility, Neurochem. Int. 179 (2024) 105832. 10.1016/j.neuint.2024.105832.

[28] N. Matsumoto, I. Hori, M.K. Kajita, T. Murase, W. Nakamura, T. Tsuji, S. Miyake, M. Inatani, Y. Konishi, Intermitochondrial signaling regulates the uniform distribution of stationary mitochondria in axons, Molecular and Cellular Neuroscience 119 (2022) 103704. 10.1016/j.mcn.2022.103704.

[29] R. Fiolka, L. Shao, E. Hesper Rego, M.W. Davidson, M.G.L. Gustafsson, Time-lapse two-color 3D imaging of live cells with doubled resolution using structured illumination, Proc. Natl. Acad. Sci. U. S. A. 109 (2012) 5311–5315. 10.1073/pnas.1119262109.

[30] J. Riedl, A.H. Crevenna, K. Kessenbrock, J.H. Yu, D. Neukirchen, M. Bista, F. Bradke, D. Jenne, T.A. Holak, Z. Werb, M. Sixt, R. Wedlich-Soldner, Lifeact: a versatile marker to visualize F-actin, Nat. Methods 5 (2008) 605–607. 10.1038/nmeth.1220.

[31] T. Idehara, Y. Tatematsu, Y. Yamaguchi, E.M. Khutoryan, A.N. Kuleshov, K. Ueda, Y. Matsuki, T. Fujiwara, The Development of 460 GHz gyrotrons for 700 MHz DNP-NMR spectroscopy, J. Infrared Millim. Terahertz Waves 36 (2015) 613–627. 10.1007/s10762-015-0150-z.

[32] J. Schindelin, I. Arganda-Carreras, E. Frise, V. Kaynig, M. Longair, T. Pietzsch, S. Preibisch, C. Rueden, S. Saalfeld, B. Schmid, J.Y. Tinevez, D.J. White, V. Hartenstein, K. Eliceiri, P. Tomancak, A. Cardona, Fiji: An open-source platform for biological-image analysis, Nat. Methods 9 (2012) 676–682. 10.1038/nmeth.2019.

[33] M. Spitzer, J. Wildenhain, J. Rappsilber, M. Tyers, BoxPlotR: A web tool for generation of box plots, Nat. Methods 11 (2014) 121–122. 10.1038/nmeth.2811.

[34] S. Fushiki, K. Matsumoto, A. Nagata, Neurite outgrowth of murine cerebellar granule cells can be enhanced by aniracetam with or without a-amino-3-hydroxy-S-methyl-4-isoxazole propionic acid (AMPA), Neurosci. Lett. 199 (1995) 171–174. 10.1016/0304-3940(95)12054-8.

[35] D. Uryu, T. Tamaru, A. Suzuki, R. Sakai, Y. Konishi, Study of local intracellular signals regulating axonal morphogenesis using a microfluidic device, Sci. Technol. Adv. Mater. 17 (2016). 10.1080/14686996.2016.1241131.

[36] C.M. Hough, D.N. Purschke, C. Bell, A.P. Kalra, P.J. Oliva, C. Huang, J.A. Tuszynski, B.J. Warkentin, F.A. Hegmann, Disassembly of microtubules by intense terahertz pulses, Biomed. Opt. Express 12 (2021) 5812. 10.1364/boe.433240.

[37] J. Sugiyama, Y. Tokunaga, M. Hishida, M. Tanaka, K. Takeuchi, D. Satoh, M. Imashimizu, Nonthermal acceleration of protein hydration by sub-terahertz irradiation, Nature Communications 14 (2023). 10.1038/s41467-023-38462-0.

[38] H. Hoshina, Order-disorder phase transition of cell membrane induced by THz irradiation, Sci. Rep. 15 (2025). 10.1038/s41598-025-99475-x.

