## Supplementary Materials for "Cellular thermometry constrains thermal contributions to sub-terahertz irradiation-enhanced axon elongation"

#### Supplementary Methods

##### *Analysis of cellular temperature*

The fluorescence signal of ERthermAC was converted to cellular temperature change ($\Delta T_{\text{cell}}$) according to the experimentally obtained standard curves using the same system at the time of measurement from HEK293T cells and CGNs, respectively (Fig. 4A, Fig. 5A). Standard curves were determined by fitting as follows:

HEK293T cells; $F/F_0 = -0.157\ T + 6.724$

CGNs; $F/F_0 = -0.110\ T + 5.028$

From the temperature changes of each cell obtained under a pulse width of 100 ms, each thermal parameter shown in Fig. S1 was calculated. The cooling constant $k_{\text{cool}}$ was calculated by fitting the decay curve after irradiation according to the following equation:

$$T(t) = (1 - C)\exp(-k_{\text{cool}}\ t) + C$$

Here, $T(t)$ represents the normalized cellular temperature and $C$ denotes the offset parameter. Waveforms obtained from eight and six separate irradiation trials of HEK293T cells and CGNs, respectively (Fig. 4C, Fig. 5C), were pooled and analyzed; as a result, $k_{\text{cool}}$ was 2.3 $s^{-1}$ in HEK293T cells and 3.3 $s^{-1}$ in CGNs. The average temperature increase $\Delta T_{\text{obs}}$ observed with 100 ms irradiation was 0.74 °C in HEK293T cells and 0.95 °C in CGNs. Assuming a constant heating rate during irradiation and a first-order cooling process, the temperature change during irradiation is expressed as $d(\Delta T)/dt = P - k_{\text{cool}}\,\Delta T$, where $P$ denotes the heating rate due to irradiation, with the initial condition $\Delta T(0) = 0$. Thus, $\Delta T_{\text{obs}} = P\ \{1 - \exp(-k_{\text{cool}}t)\}\ /\ k_{\text{cool}}$, and the temperature increase corrected for heat dissipation during 100-ms irradiation, $\Delta T_{\text{pulse}} = Pt$ is given by $\Delta T_{\text{pulse}} = [k_{\text{cool}}\ t\ /\{1 - \exp(-k_{\text{cool}}\ t)\}]\ \Delta T_{\text{obs}}$ and was 0.83 °C in HEK293T cells and 1.1 °C in CGNs during 100-ms irradiation.

Next, the changes in cellular temperature and the power density of the irradiated sub-THz waves were calculated. With repeated pulses, the baseline temperature of each waveform increased almost linearly over time. This gradual change, different from the abrupt changes in cellular temperature accompanying individual pulses, indicates a slow rise in medium temperature owing to the total input of sub-THz to the entire system. From the slope of the baseline temperature increase, the increase in medium temperature per 100-ms pulse ($\Delta T_{\text{base}}$) was estimated to be 0.087 °C for 2 mL of culture media, neglecting heat dissipation. Assuming that the density and specific heat capacity of the medium were equivalent to those of water (1g/ml and 4.2 $Jg^{-1}K^{-1}$, respectively), the energy transferred to the sample system per 100-ms pulse was estimated to be 0.73 J, corresponding to 7.3 W of the 10-W gyrotron output. For a 10 W sub-THz output, the nominal power density in the peak region within $1\sigma$ obtained from the irradiation distribution was estimated to be 7.2 $W/cm^2$ (Fig. S2). As the effective energy transfer rate calculated from the medium rise was 0.73, correcting by this value, the power density at the cell observation plane during temperature measurement was estimated to be 5.3 $W/cm^2$. In contrast, the power density in the irradiation experiment via the waveguide was 2.8 $W/cm^2$. Therefore, the temperature response obtained from the temperature measurements was scaled based on the power density and pulse widths or repetition frequencies for each irradiation condition, and the time profile of cellular temperature under waveguide irradiation conditions was estimated.

The mean absolute difference in temperature (MAD) was calculated to quantify the differences between the simulated temperature profiles. For each irradiation condition, the absolute difference in temperature from the reference condition (10 W, 1 ms–10 Hz) was calculated at each time point and averaged over the first 10 s of irradiation. All temperature profiles were calculated using the same time step (0.1 ms) and aligned at the onset of irradiation.

$$\text{MAD} = \frac{1}{N} \sum_{i=1}^{N} \left| T(t_i) - T_{ref}(t_i) \right|$$

Here, $T(t_i)$ and $T_{\text{ref}}(t_i)$ represent the simulated temperature increases at time $t_i$ under the test and reference irradiation conditions, respectively, and $N$ is the number of time points over the first 10 s of irradiation.

### Supplementary Figures and Tables

*Supplementary Fig. S1*

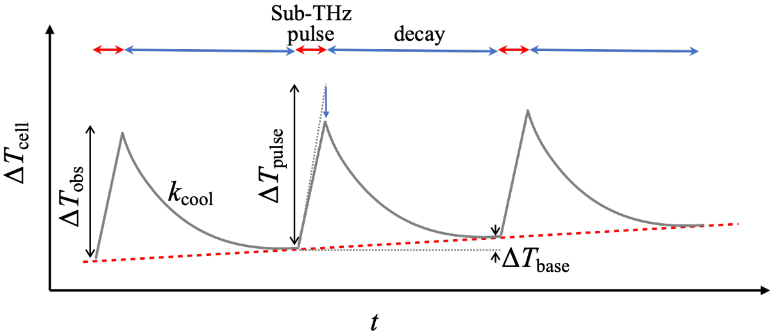


**Fig. S1. Schematic illustration of the thermal parameters estimated from cellular thermometry.**
The diagram illustrates the temperature changes during repeated sub-THz irradiation pulses and the thermal parameters used to characterize cellular heating and cooling. The observed temperature increase during irradiation ($\Delta T_{obs}$), temperature increase corrected for heat dissipation ($\Delta T_{pulse}$), and cooling rate constant ($k_{cool}$) were determined as described in the Supplementary Methods. The gray thin line shown at the second sub-THz irradiation represents the hypothetical temperature increase in the absence of heat dissipation during the pulse, while the light-blue arrow pointing downwards indicates the reduction in the $\Delta T_{obs}$ due to heat dissipation.

*Supplementary Fig. S2*

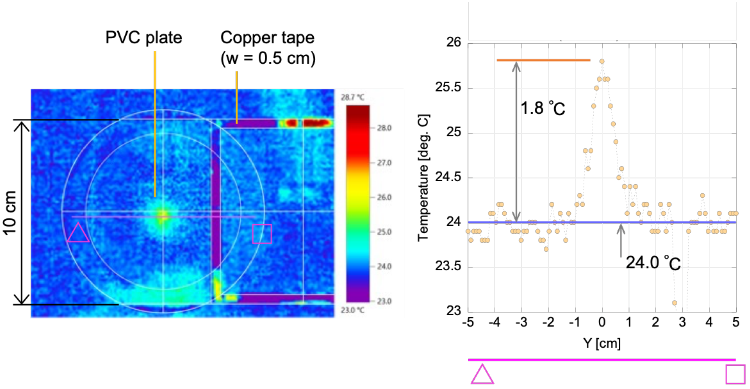


**Fig. S2. Estimation of the sub-THz irradiation distribution during cell thermometry.**
Sub-THz waves were focused and reflected on a polyvinyl chloride (PVC) plate placed on the microscope stage, and the distribution was measured using thermography (left). The temperature profile along one dimension (from the triangle to the square position) was quantified (right panel).

*Supplementary Table S1*

**Table S1.** Results of each experiment for axonal growth analysis

| Experiment (one dish each) | Non-irradiated side | | Irradiated side | | Difference (µm) |
| --- | --- | --- | --- | --- | --- |
| | n | Growth (µm) | n | Growth (µm) | |
| 10 W, 1 ms–10 Hz, LK (1) | 10 | 3.58 | 15 | 2.4 | −1.17 |
| 10 W, 1 ms–10 Hz, LK (2) | 15 | 9.92 | 15 | 9.1 | −0.82 |
| 10 W, 1 ms–10 Hz, LK (3) | 23 | 2.15 | 20 | 11.19 | +9.04 |
| 10 W, 1 ms–10 Hz, HK (1) | 14 | 1.18 | 11 | 17.56 | +16.37 |
| 10 W, 1 ms–10 Hz, HK (2) | 20 | 19.50 | 18 | 44.35 | +24.85 |
| 10 W, 1 ms–10 Hz, HK (3) | 19 | 2.21 | 19 | 11.16 | +8.94 |
| 10 W, 1 ms–10 Hz, HK (4) | 31 | 14.88 | 30 | 18.29 | +3.42 |
| 10 W, 0.5 ms–20 Hz, HK (1) | 26 | 14.03 | 27 | 11.06 | −2.97 |
| 10 W, 0.5 ms–20 Hz, HK (2) | 25 | 15.21 | 24 | 38.18 | +22.97 |
| 10 W, 0.5 ms–20 Hz, HK (3) | 21 | 4.03 | 26 | 15.30 | +11.26 |
| 10 W, 10 ms–1 Hz, HK (1) | 21 | 3.37 | 6 | 25.62 | +22.25 |
| 10 W, 10 ms–1 Hz, HK (2) | 19 | 5.78 | 16 | 30.55 | +24.77 |
| 10 W, 10 ms–1 Hz, HK (3) | 19 | 14.73 | 30 | 21.65 | +6.92 |
| 1 W, 10 ms–10 Hz, HK (1) | 18 | 12.06 | 19 | 17.16 | +5.10 |
| 1 W, 10 ms–10 Hz, HK (2) | 15 | 4.00 | 25 | 0.01 | −3.99 |
| 1 W, 10 ms–10 Hz, HK (3) | 14 | 21.79 | 19 | 10.84 | −10.95 |

*Each independent experiment represents one culture dish, in which axonal elongation was measured on both the irradiated and non-irradiated sides. Growth values represent the median axonal elongation for each side of the dish, and differences were calculated by subtracting the non-irradiated median from the irradiated median. Differences were calculated using unrounded median values.
